# Leveraging fluorescent sensors and fiber photometry to assess relative neurotransmitter concentrations in vivo

**DOI:** 10.64898/2026.12.15.774169

**Authors:** Samuel E. Ovrom, Ainoa Konomi-Pilkati, Carl-Fredrik Bowin, Júlia Coll-Marquès, Mathias P. Kristensen, Saanvi Vishnoi, Louise A. Hansen, Banga Liepute, Hayley B. Burm, Freja Herborg, Felix P. Mayer, Ulrik Gether

## Abstract

While fiber photometry widely tracks neurotransmitter dynamics, it typically measures only relative fluctuations. Here, we establish a generalizable photometry method to assess relative extracellular neurotransmitter concentrations. This approach aids in evaluating disease models and provides critical context for interpreting standard photometry signals.

## Introduction

The extracellular concentration of neurotransmitters (NTs) shapes the response of neighboring neurons and networks. However, it remains a major methodological challenge to assess basal levels of NTs in the brain. Indeed, assessment of basal levels is not only of physiological relevance but also of major interest in relation to both neurodegenerative diseases and mental disorders such as Parkinson’s disease, attention-deficit hyperactivity disorder (ADHD), depression and schizophrenia^1–3^. Traditionally, assessment in preclinical models has been reliant on microdialysis, thereby sacrificing temporal resolution, or electrochemical detection techniques^4^. Today, in vivo fiber photometry based on use of genetically encoded fluorescent sensors/indicators (FIs) is a common and widely applied method for investigating relative dynamics/fluctuations of NTs in awake and freely moving animals. FIs now enable the detection of a wide variety of NTs, and the repertoire of available probes continues to expand^5^.

Here, we propose a use of fiber photometry in probing basal NT concentrations across tissues and subjects. We leverage the principle that the relative fluorescence of FIs is dictated by occupancy. Because FIs are typically receptor-based^5^, specific antagonists can be applied to displace bound ligands and isolate background, ligand-independent fluorescence^6^. The resulting decrease in signal intensity between pre- and post-antagonist conditions reflects initial receptor occupancy, which is driven by baseline ligand concentration. Consequently, comparing these antagonist-induced signal shifts enables the estimation of relative baseline ligand concentrations across different tissues or subjects.

Here, we validate this method in vitro and subsequently demonstrate its in vivo utility by measuring dopamine (DA) across brain regions in wild-type mice and a construct-valid hyperdopaminergic model^7^. Consistent with established literature, these findings confirm the value of our approach for quantifying relative NT levels in preclinical disease models.

## Methods

### Chemicals and Reagents

All chemicals and reagents, unless noted otherwise, were obtained from Sigma Aldrich. pAAV-syn-dLight1.3b^8^ was a gift from Lin Tian (Addgene viral prep #13762-AAV9). Plasmids for pAAV-hSyn-GRAB-g5HT3.0^9^ and pAAV-syn-GRABr-DA3h^10^ were a gift from Yulong Li. Viruses were produced in-house.

### Prenatal primary cultures

Primary striatal neurons were isolated from E19 Wistar rat embryos of mixed sex (Charles River, Wilmington, MA). Following extraction, brains were kept in ice-cold HBSS containing 30 mM glucose, 10 mM HEPES (pH 7.4), 1 mM sodium pyruvate, 100 U/mL penicillin, and 100 μg/mL streptomycin. Striatal tissue was dissected from coronal sections by puncture and enzymatically dissociated with papain (84.8 μgP/mL; Worthington, Lakewood, NJ) for 25 min at 37°C. Following washing in Neurobasal medium supplemented with 2% GlutaMAX, 4% FBS, 2% B27 Plus, and 1% penicillin/streptomycin (Thermo Fisher Scientific, Waltham, MA), tissue was triturated using fire-polished Pasteur pipettes of varying diameters and filtered through a 70 μm strainer. Cells were seeded at 250,000 cells/well in supplemented Neurobasal medium on poly-D-lysine/laminin-coated glass coverslips (18 or 25 mm diameter, #1.5, 0.17 mm thickness; 64-0715, Scandidact). Cultures were maintained at 37°C, 5% CO_2_, and 95% humidity, with serum-free medium introduced after 24 h. Glial proliferation was suppressed with 6.7 μg/mL 5-fluoro-2′-deoxyuridine (FDU) at DIV 7–9. Neurons were used at DIV 14–21, with partial medium replacement every 3–4 days.

### Viral delivery

Prenatal cultures were transduced at DIV 4–7 and used for live imaging following 10–14 days of viral expression. Expression of GPCR-FIs was achieved using AAV2.9-hSyn-GRABrDA3h (3.4x10^12vg/mL), AAV2.9-hSyn-GRAB-5HT3.0 (7.3x10^12) or AAV9-hSyn-dLight1.3b (2.6x10^13 vg/ml; addgene 135762-AAV9) at MOI: 20,000–40,000 vg/cell.

### Live imaging

Live-cell fluorescence imaging was performed on a Zeiss Axio Observer microscope equipped with a 20×/0.8 PApo objective (Zeiss), Definite Focus 3 and a Warner RC-42LP open-bath chamber. GPCR-FI fluorescence was recorded using an ORCA-Flash4.0 v3 C13440-20CU (Hamamatsu) and a Colibri 7 FR-R[G/Y]BV-UV illumination system (Zeiss), a 495 nm dichroic beamsplitter (FF495-Di03-25x36, Semrock), and a 540/80 nm emission filter (FF01-540/80-25, Semrock), with acquisition intervals of 10 s. Continuous perfusion of aCSF and pharmacological compounds was achieved using a Minipuls 3 peristaltic pump (Gilson) connected to 1.02 mm diameter inlet tubing, with aCSF delivered at approximately 1 mL/min. GRAB5HT3.0 was antagonized using 10 µM of RS 23597-190 (MedChemExpress, Monmouth Junction, NJ, USA).

### Data analysis

Fluorescence time series were processed in ImageJ (NIH, USA), including motion correction with the Template Matching plugin and neuronal region of interest (ROI) generation using Time Series Analyzer V3. Fluorescence intensity was quantified for each ROI throughout the recordings. Traces were background-subtracted and expressed as F/F_0_, with F_0_ defined as the average fluorescence preceding stimulation. Further processing, statistical analysis, and visualization were performed using RStudio and GraphPad Prism 10.1.1 (GraphPad Software, San Diego, CA, USA).

### Fiber photometry

Wild-type mice for antagonist dose-response experiments were supplied by Charles River. DA transporter (DAT) mutant (DATI312F/D421N^+/+^) and wildtype littermate mice were bred as previously described^7^. Adult mice were housed in groups of 1-4 mice per cage on a 12-hour light/dark cycle with ad libitum chow and water. All studies were conducted in accordance with the institutional regulations and guidelines of the University of Copenhagen and the Danish Animal Experimentation Inspectorate (license number 2022-15-0201-01216).

Mice underwent stereotactic surgery to inject pAAV2.9-hSyn-GRAB-g5HT3.0 or AAV9-hSyn-dLight1.3b and implant a fiber optic cannula (200 µm diameter, 0.37 numerical aperture, 1.25 mm diameter; Neurophotometrics, MBF Bioscience, Williston, VT, USA) in the target regions. The orbitofrontal cortex was targeted using AP 2.4, ML 0.3, DV -2.7 (all in mm rel. to bregma) and the ventral and dorsal striatum were targeted as described in^7^. The surgery procedure was as previously described^7^. 300nL of virus at a concentration of 6x10^12 GC/mL was injected at the target area, as well as 100nL 0.15mm above and below the target. Following surgery, a 3-week period was observed to allow recovery and viral expression.

The experimental procedures began with mice being attached to patch cords (Doric Lenses, Franquet, QC, Canada) via metal mating sleeves (Thor Labs, Newton, NJ, USA) and placed in a 40x40cm open-field chamber for 15 minutes. In dose-response experiments, i.p. injections of RS 23597-190 were then performed. Mice received doses (5, 10, and 20mg/kg) in increasing order across sessions separated by 4 days. For basal level comparison experiments, mice were given SCH-23390 (Sigma Aldrich, St. Louis, MO, USA) i.p. at a dose of 10mg/kg. Recording proceeded for 30 minutes following injection. The excitation wavelength was 470nm and power was ∼50uW (Neurophotometrics, MBF Bioscience, Williston, VT, USA).

Data was processed using a 7-10-minute post-injection window to determine F0, as this represented the earliest window in which the post-injection photometry signals were linear, indicating full effect of the drug. dFF was calculated with F0 as the mean of this period. The pre-injection period to which this F0 period was compared was the 3-minute window from 10-7 minutes pre-injection. These values were compared statistically between regions using an unpaired t-test. Data across genotypes was analyzed in a 2-way ANOVA with post-hoc Fisher’s LSD tests for comparison of groups. Data was processed in python and statistics were performed with Graphpad Prism.

## Results

The fluorescence of FIs based on G protein coupled receptors (GPCR-FI) is governed by fractional ligand occupancy, yielding sigmoidal concentration–response curves when plotted against log ligand concentration (Fig. 1A). Antagonist exposure blocks this ligand-induced fluorescence response^6,10^. Consequently, adding a saturating concentration of an antagonist reduces GPCR-FI fluorescence in proportion to the ligand concentration (Fig. 1B). To demonstrate this principle, we sequentially applied two concentrations of serotonin (5-HT) to cultured neurons expressing a GPCR-FI (GRAB-5HT3.0) for 5-HT, followed by the addition of an antagonist (RS 23597-190, 10µM;^9^). As shown in Fig. 1C and D, antagonist application yielded a significantly greater decrease in ΔF/F_0_ (dFF) in cells exposed to 150 nM 5-HT compared to those exposed to 33 nM 5-HT. Moreover, if the EC50, hill slope, maximal and minimal fluorescence of a GPCR-FI in a given system are known, the absolute concentrations can be determined. As depicted in Fig.1E, we applied two “unknown” concentrations (33nM, 150nM) and a saturating concentration (100µM) of 5-HT, followed by antagonist application. Defining Fmax and Fmin as fluorescence in presence of saturating concentrations of the ligand or the antagonist, respectively, and using the EC50 obtained from Fig1A, we determined the unknown concentrations as 37.3 (+/-9.4; SEM) and 146.5 (+/-23.3; SEM) nM using the equation [*L*]=EC50((*Y*−Fmin)/(Fmax−Y)), where Y represents the relative fluorescence in presence of the “unknown” concentrations (Fig1F-G).

**Figure 1:**
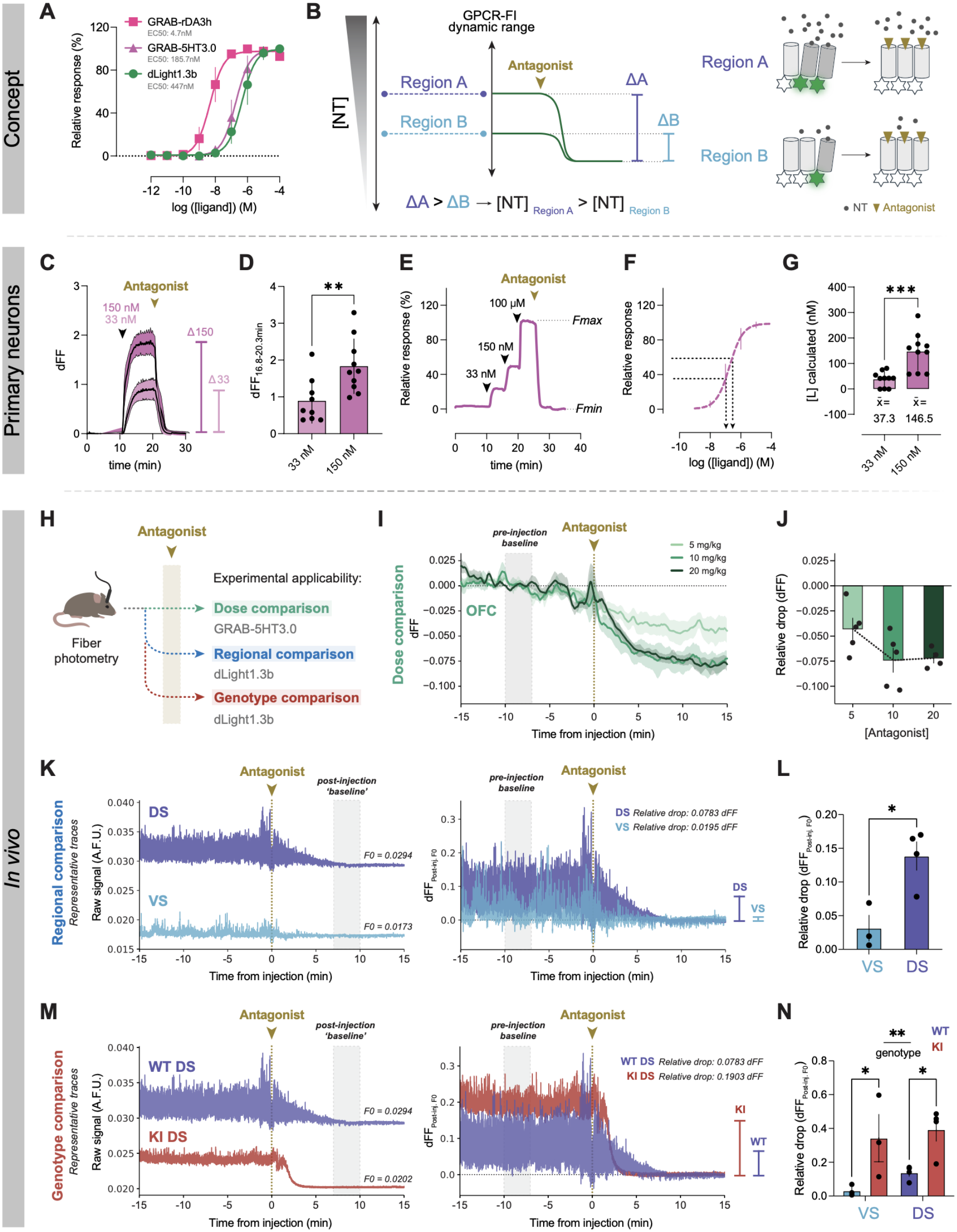
Conceptual background and application of genetically encoded FIs to extract neurotransmitter concentrations. **A** The relative occupancy of GPCR-FI by NTs shapes the GPCR-FI-derived fluorescence in a concentration dependent manner. Obtained EC50s: Dlight1.3b=447nM; GRABrDA3h=4.7nM; GRAB5HT3.0=185.7nM). **B** Scheme indicating the theoretical principle. Application of an antagonist prevents ligand-induced fluorescence of GPCR-FIs. The relative delta in fluorescence is dependent on the relative occupancy of the GPCR-FI prior to addition of the antagonist. **C-D:** In vitro verification of the concept utilizing the GPCR-FI for serotonin, GRAB5HT3.0. **C:** GRAB5HT3.0-derived fluorescence upon application of two different concentrations of serotonin and subsequent addition of an antagonist (RS 23597-190, 10 µM). **D:** dFF-quantification for the two different serotonin concentrations (**=P<0.01; unpaired t-test). **E-F**: Absolute quantification of unknown concentrations utilizing GPCR-FIs. **E** Cells expressing GRAB5HT3.0 were exposed to two “unknown” concentrations, 33 and 150nM, respectively. Followed by addition of a saturating concentration of serotonin (100µM) and a saturation concentration of an antagonist (RS 23597-190, 10 µM) to determine Fmax and Fmin, respectively. **F:** These parameters were then projected onto the dose-response curve obtained from panel A. **G:** The placement of these ‘unknown’ concentrations on this curve was used to calculate their concentrations (***=P≤0.001, unpaired t-test with Welch’s correction). **H:** Cartoon representing in vivo experimental applications demonstrated in this study. **I-J:** Demonstration of dose-response property of antagonist-induced GPCR-FI fluorescence response. **I:** Mean GRAB-5HT3.0 fluorescent responses to increasing doses of antagonist. Shaded areas represent 95% CI. **J:** Quantified dose-response of the relative decrease in fluorescence upon antagonist administration. **K-L:** Demonstration of regional tissue concentration comparison. **K:** Raw representative traces from the DS and VS of WT mice (left). Processed dFF plots of these traces using post-injection mean as baseline F0 (right). **L:** Relative antagonist-induced dFF drops across VS and DS for all mice. (Unpaired t-test: p=0.0195; VS n=3; DS n=4). **M-N:** Demonstration of between-genotype comparison. **M** Raw representative DS traces from WT and DAT-I312F/D421N+/+ knock-in (KI) mice (left). Processed dFF plots for these traces (right). **N:** Relative antagonist-induced dFF drops for VS and DS across both genotypes. (2-way ANOVA: genotype effect: F(1,10)=15.17, p=0.0030; region effect: F(1,10)=1.175, p=0.3038; interaction effect: F(1,10)=0.1508, p=0.7059; WT VS n=3, WT DS n=4, KI VS n=3, KI DS n=4).

Using this principle to determine basal tissue concentrations in vivo (Fig1H) relies on administration of receptor antagonists at a saturating dose. To demonstrate the process of determining this dose, we virally delivered GRAB-5HT3.0 into the orbitofrontal cortex of wild-type mice. Following a 3-week incubation period, RS 23597-190 was injected at increasing doses of 5, 10, and 20 mg/kg (i.p.) in subsequent sessions (Fig 1I-J). The resulting relative decreases in fluorescence exhibit a clear dose-response to the antagonist, with a floor effect achieved with 10mg/kg (Fig. 1J).

To apply this principle in vivo, we sought to address a point of interest in the DA field: the relative basal extracellular concentrations between brain regions, e.g. the ventral and dorsal striatum (VS and DS, respectively)^11^. Thus, we delivered dLight1.3b to these brain regions and, following a 3-week incubation, delivered the antagonist SCH-23390 at a saturating dose (Fig. 1K). This caused a rapid reduction in dLight1.3b-derived fluorescence in both brain regions (Fig. 1K). Because the sensors were saturated, stable post-injection fluorescence reflects more of a true F0 than the pre-injection fluorescence (see Discussion). Normalizing signals to their post-injection fluorescence reveals a larger antagonist-induced drop in signal from the dorsal striatum (Fig. 1L). This indicates higher basal levels of DA in the DS than the VS and shows the applicability of this method in comparing NT levels across tissue.

To further exemplify the applicability of this method as an assessment tool for preclinical disease models, dLight1.3b was expressed in WT and DAT-I312F/D421N^+/+^ mice, a patient-derived model that has been shown to display elevated extracellular DA^7^. Delivery of SCH-23390 revealed higher basal levels of DA in both brain regions of the mutant model, agreeing with previously published data and underlining the suitability of this approach (Fig. 1M and N).

## Discussion

Here, we report a generalizable principle to determine basal extracellular concentrations of NTs using FIs. The use of genetically encoded FIs and in vivo fiber photometry has revolutionized neuroscience, with improved and novel FIs being introduced at an astonishing rate. Relative increases in FI fluorescence have previously been shown to track drug-induced elevations in extracellular NTs, thereby allowing to determine the efficacy of drugs in vivo^12^. The principle presented herein now allows researchers to determine the relative extracellular concentration of a wide range of NTs without the need for additional equipment, solely relying on the availability of antagonists for the respective FIs. We evaluated this approach in vitro and in vivo, and reliably detected differences in NTs in controlled in vitro settings (Fig 1C-G), as well as across brain regions in WT mice (Fig1K-L) and in a validated disease model displaying hyperdopaminergia (Fig1M-N).

The availability of FIs with different spectra can be exploited to determine the concentrations of different NTs simultaneously. Yet, potential crosstalk between the FIs and the selected antagonists must be evaluated. As shown in Fig1E-G, the principle may further be applied to estimate absolute concentrations of NTs, if the EC50, Fmax, Fmin and Hill slope of the GPCR-FI in use are known for the system under scrutiny. However, determining Fmax in vivo requires application of the respective ligand or suited agonists at saturating concentrations, potentially rendering this a terminal procedure. Moreover, based on the sensitivity of intensity-based measurements to expression levels and movement artifacts, absolute quantifications should be interpreted with care. Consequently, for absolute quantification, fluorescence lifetime photometry (FLiP) represents the preferable method^5^. Importantly, the selected full antagonists must not induce conformational states of FIs that result in changes in fluorescence that differ from the ligand-unoccupied state and must be administered at saturating doses. Suitable antagonists are typically identified and described in the original publications for FIs, and the community has access to a rich and commercially available pharmacological toolbox for GPCR-based FIs.

Beyond its utility to determine differences in basal NT levels across tissues and animals, the method presented herein addresses a pervasive issue associated within the fiber photometry field: a lack of true baseline period without biological sensor activity. Due to inconsistency in probe placement, fiber quality and sensor expression, signal normalization is a critical step in pre-processing fiber photometry data. Without a true baseline period, the proper method of normalization is widely debated. Notably, our method exposes a true baseline, allowing for substantially greater precision in data normalization. This baseline is not dependent on choice of sensor; instead, it represents the lower bound of the dynamic range of the sensor used. Given a sufficient dose of suitable antagonist, the endogenous ligand-induced fluorescence will be adequately obliterated to levels below the detection limit. The remaining signal is therefore noise. The raw values of the antagonist-induced baseline period are thus dependent primarily on excitation power and fiber conductance. For this reason, we recommend assessing these data based on dFF normalization rather than z-scoring, because the mean of this baseline period is more directly indicative of these variables than the variance of this period.

Additionally, we recommend choosing a sensor known to have limited bleaching. Correction for bleaching is possible but difficult for fiber photometry data recorded during pharmacological intervention. Excitation power levels should therefore also be chosen to limit bleaching, and if significant bleaching is inevitable, isosbestic power should be chosen such that isosbestic decay rate matches the decay of biological signal in the absence of pharmacology. Pilot experiments to inform these choices are therefore valuable and can result in far simpler data preprocessing. Simpler data preprocessing often leads to more reliable results and conclusions.

Consequently, our findings demonstrate the validity and value of this proposed method in determining relative NT basal tissue concentrations across brain regions, thereby enabling scientists to evaluate the impact of genetic, environmental and pharmacological insults to their experimental subjects.

## Author Contributions

SO, MPK, HBB, JCM performed surgeries. SO, JCM, HBB, FPM performed in vivo experiments, SO and JCM analyzed in vivo fiber photometry, AKP, CFB, SV, LAH, BL and FPM performed in vitro recordings and data analysis, SO and FPM wrote the initial draft. FPM and UG conceptualized and oversaw the study and received significant input from all authors.

